# Effects of Glaucoma on Gaze Behavior during the Exploration of a Virtual City — a pilot study

**DOI:** 10.64898/2026.12.11.773226

**Authors:** Safa Andac, Jasmin L. Walter, Khaldoon O. Al-Nosairy, Peter König, Michael B. Hoffmann

**Author notes:** Contributed equally (Peter König, Michael B. Hoffmann). **Correspondent details:** Michael B. Hoffmann, Department of Ophthalmology, Otto-von-Guericke University Magdeburg, Section for Clinical and Experimental Sensory Physiology, Leipziger Str. 44, 39120 Magdeburg, Germany.

## Abstract

**Purpose:** To address the relevance of glaucomatous damage for activities of daily living, we investigated the impact of glaucoma on mechanisms underlying everyday navigation behavior.

**Methods:** We assessed gaze behavior during free exploration of a virtual reality (VR) city in nine participants with glaucoma and nine age-matched controls. Eye movements were recorded during 30 minutes of immersive VR exploration, while participants remained seated and navigated using controllers. The gaze analysis focused on the buildings as regions of interest. Two complementary measures of visual exploration were extracted from gaze behavior: a local measure reflecting sustained attention (dwell time at individual buildings), and a global measure reflecting how strongly gaze behavior links buildings across the VR-city (node degree centrality, NDC). Mixed-effect models were conducted between visual function outcomes of the better eye and VR outcome.

**Results:** No group differences were found for dwell time (glaucoma: 0.45 s; controls: 0.44 s; *p* = .692). In contrast, NDC was reduced in glaucoma by 25% (*p* = .004). Lower NDC was associated with thinner peripapillary retinal nerve fibre layer (*p* = .04; R² = .27) and poorer visual acuity (*p* = .001; R² = .28).

**Conclusions:** The link between glaucomatous retinal damage and gaze strategies during visual exploration of a VR-city, highlights the relevance of glaucoma for navigation-related activities of daily living.

## Introduction

Glaucoma progressively damages retinal ganglion cells leading to visual field loss and subsequent effects on brain structure and function^1^ and everyday mobility^2^. Previous studies have reported altered walking patterns and difficulties in wayfinding among patients with glaucoma^3,4^. Wayfinding requires identifying relevant features, such as obstacles and landmarks, and establishing their spatial relationships. Gathering this information involves directing gaze toward individual features and shifting gaze between different parts of the surroundings^5^. These aspects of gaze behavior are altered in glaucoma^6–8^. Consequently, an understanding of how glaucoma affects gaze in the context of explorative activities might uncover the impact of retinal damage in glaucoma on high-level behavior.

Previous studies report that the effects of glaucoma on eye movements and gaze behavior depend on task demands. In screen-based tasks, fixation durations were shorter during driving-video viewing^6^, longer during scene viewing and reading^7,9^, and unchanged during static-image search^10^. In a real-world visual search task, successful performance was associated with gaze shifts toward the visual field defect^8^. Virtual reality (VR) navigation studies likewise highlight the role of visual scene complexity and retinal damage in abnormal navigation: Daga et al.^4^ found that participants with glaucoma needed more time to complete wayfinding tasks during presentation of multiple visual cues compared to a single cue presentation. In our previous VR path-integration study we found longer tavel times were along a prescribed route to be dependent on peripapillary retinal nerve fiber layer (pRNFL) thinning.^11^ These findings link glaucomatous damage to changes in task- and prescribed route performance. This raises the question of how glaucomatous damage impacts gaze behavior during unconstrained explorative behavior.

To investigate unconstrained gaze organization, Walter et al.^12^ developed a VR-city paradigm combining a controlled naturalistic environment – participants to inspect individual buildings while gathering information about their spatial relationships –with graph-based gaze analysis. In this approach, the exploratory gaze is analyzed as a graph, with buildings as nodes and gaze transitions between buildings as edges. Within this framework, node degree centrality (NDC) counts the distinct buildings viewed immediately before or after a given building, describing its connectivity within the gaze graph. This paradigm provides key insights to scrutinize exploration in two levels: (1) local gaze attention, the duration of local sustained visual attention to individual buildings, measured by dwell time, and (2) global gaze connectivity, the organization of gaze transitions across the environment, measured by node degree centrality (NDC).

So far, studies investigating such gaze behavior have only been conducted for simulated deficits rather than actual eye diseases. In a VR-supermarket paradigm, simulated central and peripheral vision loss slowed target search, especially under peripheral loss^13^; repeated searches improved performance and changed orienting behavior^14^. In our previous VR-city study with healthy participants, simulated peripheral scotoma prolonged building dwell time, whereas neither central nor peripheral simulation produced a difference in gaze-graph connectivity^15^. These simulation studies provide a controlled account of short-term effects of temporary visual field restrictions. With patient studies this can be extended to effects of chronic damage to investigate potential long-term visuo-motor adaptations. Indeed, real and simulated peripheral visual field loss can produce different gaze behavior despite similar VR task performance.^16^ The application of the above VR-city paradigm^12,15^ to glaucoma allows the investigation of the effect chronic retinal damage on gaze during complex unrestrained explorative behavior.

To address this gap, the present study compared local and global gaze behavior during 30 minutes of free VR-city exploration in participants with glaucoma (GL) and age-matched healthy controls (HC). We tested two hypotheses: (1) longer dwell times on individual buildings in GL than in HC, and (2) lower NDC in GL than in HC, as a potential effect of long-term adaptation on exploratory gaze behavior. If present, such effects should be expected to be related to the degree of retinal damage and visual function loss.

## Methods

To examine gaze behavior during the exploration of a VR-city, we combined eye-tracking in VR and ophthalmological characterization in an observational case-control study. Participants underwent a sequence of ophthalmological characterization, VR familiarization, 30 min of exploration in VR with gaze recording, and a final pointing task (Figure 1). All data were collected at the University Eye Clinic, Otto-von-Guericke University Magdeburg (OVGU), Germany. The study followed the Declaration of Helsinki and was approved by the local ethics committee of OVGU. All participants provided written informed consent before taking part.

**Figure 1.**
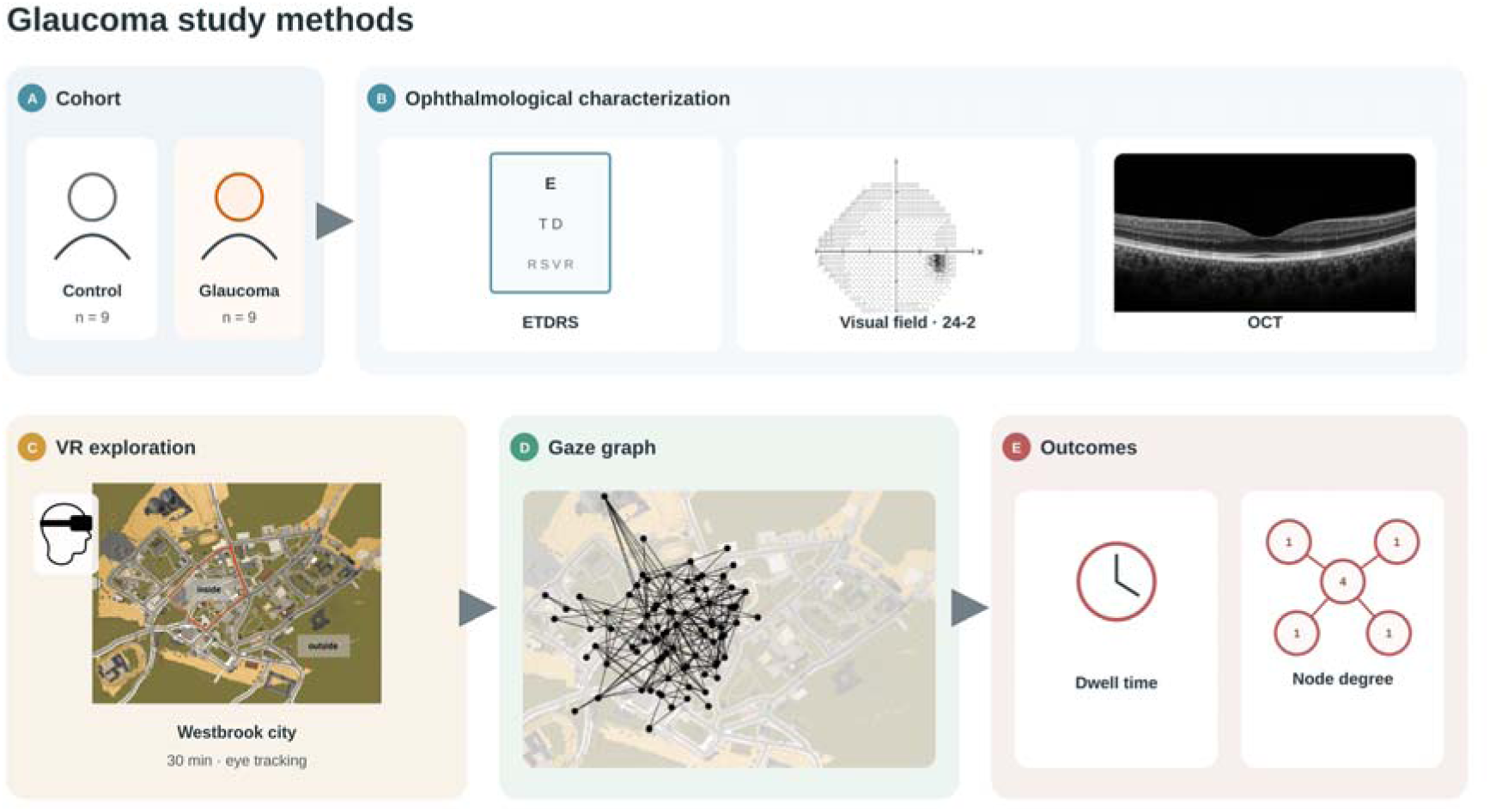
Study paradigm. **(A)** The cohort included a control group (n = 9) and a glaucoma group (n = 9). **(B)** Ophthalmological characterization comprised ETDRS BCVA assessment, 24-2 visual field testing, and OCT. **(C)** Participants explored the VR-city of Westbrook for 30 min while gaze was recorded. **(D)** Building-to-building gaze transitions were represented as a gaze graph. **(E)** Dwell time and node degree centrality were derived as local and global gaze outcomes, respectively.

### Participants

We recruited 11 control participants and 10 participants with glaucoma. One control participant was excluded from the analysis because of a system error. One participant from each group developed cybersickness and was unable to complete the exploration phase. After these exclusions, the final cohort included nine participants with glaucoma (GL, *n* = 9) and nine age-matched control participants (HC, n = 9; Figure 1A). To relate behavior in VR to visual function, all participants underwent initial ophthalmological characterization before performing the VR experiment.

### Ophthalmological characterization

We characterized participants using measures of visual acuity, visual field sensitivity, and retinal structure (Figure 1B). Best-corrected visual acuity (BCVA) was measured monocularly at a distance of 4 m with Early Treatment Diabetic Retinopathy Study (ETDRS) charts. Visual field for each eye was assessed with a Humphrey Field Analyzer 3 using the Swedish Interactive Threshold Algorithm 24-2 protocol (SITA-Fast; Carl Zeiss Meditec, Jena, Germany). pRNFL thickness along a 3.4-mm-diameter circle was measured by optical coherence tomography (OCT) with the Spectralis Glaucoma Module (Heidelberg Engineering, Heidelberg, Germany). All scans met the image quality with signal-to-noise ratio greater than 15 dB.

We classified glaucoma severity from visual field sensitivity according to the Hodapp–Parrish–Anderson criteria^17^. Participant characteristics and eye-specific BCVA, MD, and pRNFL measurements are reported in Supplementary Table S1.

### Inclusion and exclusion criteria

Individuals in the control group (HC) had normal visual function based on BCVA (≥ 1.0, in decimal) and normal visual field mean deviation in each eye. Eligibility for the glaucoma group (GL) included the following criteria: (1) an open anterior chamber angle, (2) visual field loss, and (3) a glaucomatous optic-disc abnormality (cup-to-disc ratio ≥ 0.7 or neuroretinal-rim notching). For both groups, exclusion criteria were color-vision deficiency, epilepsy, a history of motion sickness, a systemic condition that restricted use of the VR equipment, and an ocular condition other than glaucoma that affected visual function.

### VR exploration paradigm

As detailed below in Procedure, the VR protocol included preparation, familiarization, a 30-min exploration phase, in which the study data for later analysis were collected, and a subsequent pointing task. Both groups viewed the same VR-city through the native binocular field of view of the head-mounted display (HMD).

#### Apparatus and virtual environment

The paradigm was implemented with an HTC Vive Pro Eye HMD (HTC Corporation, Xindian, Taiwan), which provided a 110° diagonal binocular field of view (approximately 107° × 108°) at a refresh rate of 90 Hz. Its integrated Tobii eye tracker (Tobii Technology, Stockholm, Sweden) recorded binocular gaze. We used the software, VIVE SRanipal SDK, to integrate the eye tracker with Unity. During the experiment, binocular gaze data were synchronized with experimental variables and recorded in Unity at 90 Hz.

Two motion-tracked controllers were used for interaction and speed adjustment. A Vive Tracker v2.0 recorded body orientation. The paradigm ran on a computer equipped with an NVIDIA GeForce RTX 4090 graphics card (NVIDIA Corporation, Santa Clara, CA, USA) and at least 16 GB of RAM, maintaining a frame rate of 90 frames per second.

The virtual environment was developed and rendered in Unity 2019.4.11f (Unity Technologies, San Francisco, CA, USA). SteamVR handled tracking of the headset, controllers, and body tracker while Unity accessed gaze data from the headset’s built-in eye tracker through the VIVE SRanipal SDK.

Our VR-city, Westbrook, contained 244 buildings across 75 virtual hectares. Because the full city could not be explored within the 30-min session, we restricted participants’ movement to a central “inside” region by blocking roads with trees and police cars (Figure 1C). Participants could move only within this inside region, although the surrounding “outside” region remained visible and its buildings could still be viewed. The inside region contained 50 buildings, whereas the outside region contained 194. We therefore included REGION (inside or outside) in the statistical models to account for this structural difference as a potential confounding factor.

#### Procedure

##### Preparation

Before entering the virtual environment, participants were introduced to the HMD and controllers and received instructions for each phase of the VR procedure. We demonstrated the controller inputs used for movement before testing. To capture whole-body orientation while minimizing unrelated tracker movement, we attached the body tracker to a belt along the spine at approximately the third to fifth lumbar vertebrae (L3–L5). The HMD was adjusted to provide a clear binocular image, and participants remained seated on a swivel chair throughout the experiment.

##### Familiarization

To familiarize participants with the equipment, they first practiced movement and controller interactions in a small virtual training environment. To practice movement in VR, they were asked to walk to a visible statue separated from them by a glass wall, which required navigating around the obstacle through a combination of controller input and body rotation. After reaching the statue, they practiced photographing it with the controller held in the right hand to prepare for the exploration phase. Familiarization lasted approximately 5 min and continued until the participant could use the movement controls comfortably.

##### Exploration phase

Before exploration, participants received the instruction that they would visit Westbrook after a street-art event. As indicated in Figure 1C, they were asked to explore for 30 min as tourists without giving further instructions and to photograph any objects or locations that attracted their interest. Further, we told them that a task would follow after the exploration phase, to encourage attention during exploration rather than directing participants toward predefined visual targets.

After adjustment of the interpupillary distance, we calibrated the eye tracker with the standard SRanipal procedure. Exploration began only after successful calibration and validation of eye-tracking accuracy. During exploration, gaze direction was recorded continuously, with each building defined as a region of interest.

To reduce cybersickness without shortening the recorded exploration, we divided the 30-min session into three 10-min recording periods separated by scheduled 5-min breaks. Participants could request additional breaks if needed. Recording and the VR protocol were paused during every break. Because participants removed the HMD during scheduled breaks, we recalibrated and validated the eye tracker before exploration resumed.

##### Pointing task

After exploration, participants were invited to complete a spatial pointing task in Westbrook to assess their knowledge of the environment. Of the final cohort, eight HC and seven GL participants completed at least about 70% of the pointing task. Some stopped before completing the task because they reported fatigue or decided not to proceed further.

At predefined locations within the inside region, an image of a target building was presented. Participants indicated the remembered direction of that building relative to their current position by double-pressing the controller trigger. When uncertain, they were instructed to provide their best estimate. Participants moved to a new predefined location after every four trials. The task comprised 24 trials, although some participants were unable to complete all trials. Pointing performance was defined as the absolute angular difference between the target direction and the response direction.

#### Eye-tracking preprocessing

We processed the eye-tracking data with the gaze-graph pipeline described by Walter et al.^12^ The pipeline addressed data completeness before identifying sustained observations. First, we calculated the proportion of missing samples for each participant. No participant exceeded a 30% missing-sample threshold, so no datasets were excluded at this step. Second, we interpolated missing intervals shorter than 266.66 ms when the samples on both sides were assigned to the same building, assigning the interval to that building. Third, we removed dwell-time events shorter than 266.66 ms such that the analysis retained only sustained observations.

As participants could look at the same building repeatedly, we aggregated these observations by calculating the median dwell time for each unique participant–building pair. These participant–building pairs formed the observation level for the statistical models.

The gaze analyses included nine GL and nine HC participants. After preprocessing, the analysis comprised 1,349 participant–building observations across 116 buildings.

#### Outcome measures

We derived two complementary outcomes from gaze recorded during exploration. Whereas dwell time captured local visual attention to a building, node degree centrality captured how that building was situated within the participant’s broader sequence of gaze transitions.

1. **Dwell time** was defined as the duration for which a participant continuously viewed a building without transitioning to another building. A dwell-time event could therefore contain multiple consecutive fixations on the same building (Figure 1E).
2. **Node degree centrality (NDC)** represented global visual exploration. To derive NDC, we constructed a gaze graph for each participant by treating buildings as nodes and consecutive transitions between buildings as edges (Figure 1D). For a given building, NDC was the number of unique buildings viewed immediately before or immediately after that building. (Figure 1E).

### Analysis and statistics

Analyses were performed in R (version 4.5.0). Because observations were nested within both participants and buildings, we fitted hierarchical generalized linear mixed models separately for dwell time and NDC with the *lme4* package.^18^ Participant and building were included as random effects to account for repeated observations and building-specific variation.

We selected the model family for each outcome according to its distribution. Dwell time was positive and right-skewed and was therefore modeled with a gamma distribution and inverse link, whereas NDC was a count and was therefore modeled with a Poisson distribution and log link. For each outcome, we compared nested models with likelihood-ratio tests (LRTs). Beginning with an intercept-only model, we added REGION (inside or outside) to account for the city structure, then GROUP (GL or HC), and finally the REGION × GROUP interaction. This sequence tested the group effect only after accounting for region. We used estimated marginal means (EMMs) from the additive model for pairwise REGION and GROUP comparisons on the response scale, with Tukey adjustment for multiple comparisons.^19^

Finally, to extend the group comparison in gaze-behavior analysis as exploration, we used regression analyses to examine associations of NDC with retinal structure and visual function, selecting better and worse eyes based on MD values.

## Results

To examine how glaucoma was associated with visual exploration, we compared gaze behavior in HC and GL during 30 min of exploration of the same VR-city. In our analysis, we also assessed REGION, i.e. whether buildings were inside or outside the region accessible to participants, while buildings outside this region remained visible and could also be viewed. Specifically, we assessed how dwell time and NDC differed between groups, complemented by an analysis of associations of NDC with visual function and retinal integrity.

### Dwell Time – Local Gaze Pattern

To test whether glaucoma was associated with local gaze behavior during exploration, we analyzed dwell time as a measure of sustained visual attention to individual buildings. We found that the dwell time was comparable in HC and GL. Adding REGION to the null model with participant and building random intercepts significantly improved model fit (*p* < .001). After REGION had been accounted for, adding GROUP did not improve model fit (*p* = .693), and neither did the REGION × GROUP interaction (*p* = .322). Mean dwell time, adjusted for REGION, was 0.44 s (95% CI [0.40, 0.49]) in HC and 0.45 s (95% CI [0.41, 0.50]) in GL (p = .692; Figure 2A), showing similarity between the two groups. Table 1 summarizes the model comparisons; Supplementary Table S2 gives the full estimates.

**Figure 2.**
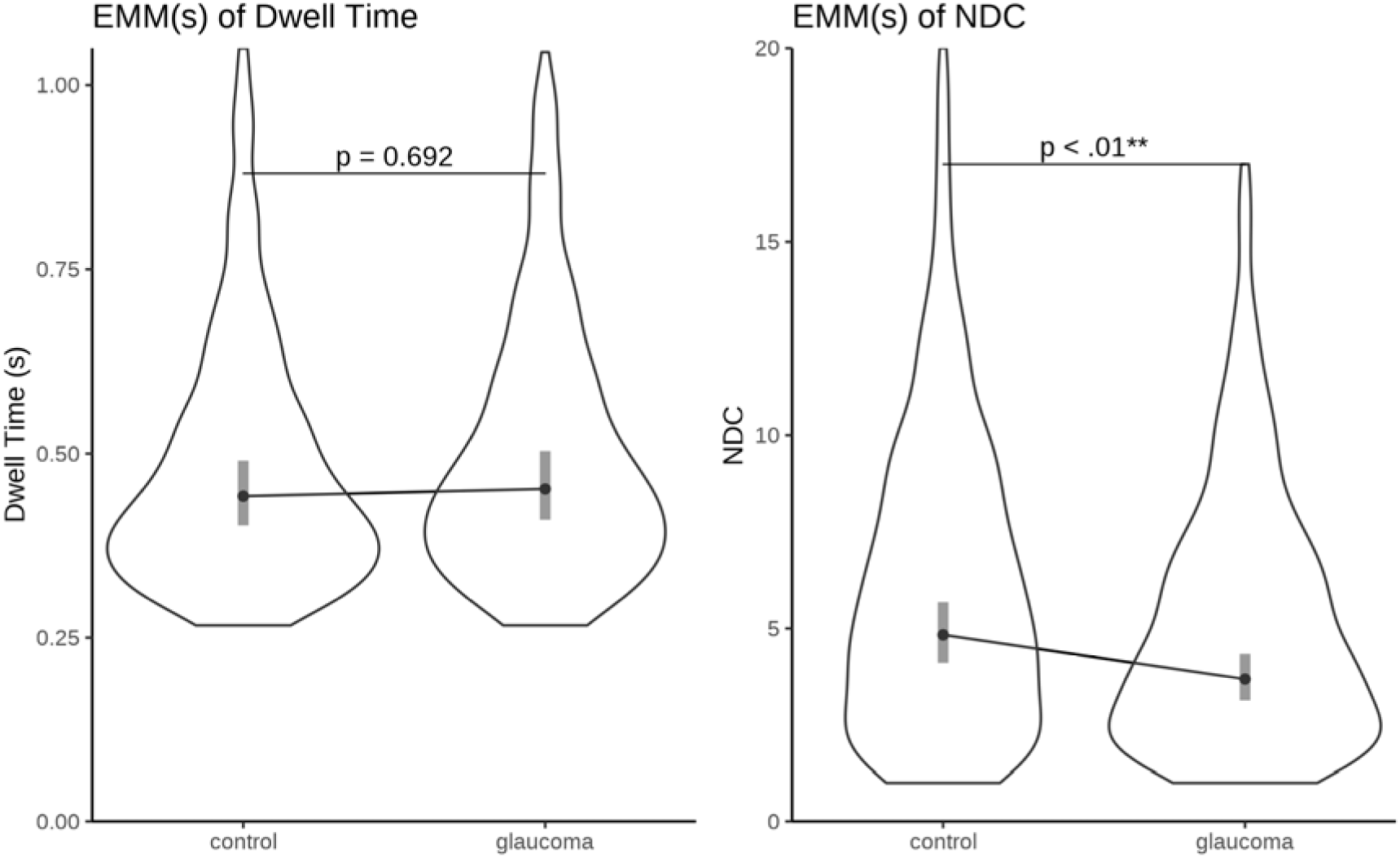
Effect of group on dwell time and node degree centrality (NDC). Violin plots show the raw distributions; black points and vertical lines show estimated marginal means and 95% confidence intervals from the additive generalized linear mixed models, adjusted for REGION; the models included participant and building random intercepts. (A) Dwell time did not differ between HC and GL. (B) NDC was lower in GL than in HC.

**Table 1.**
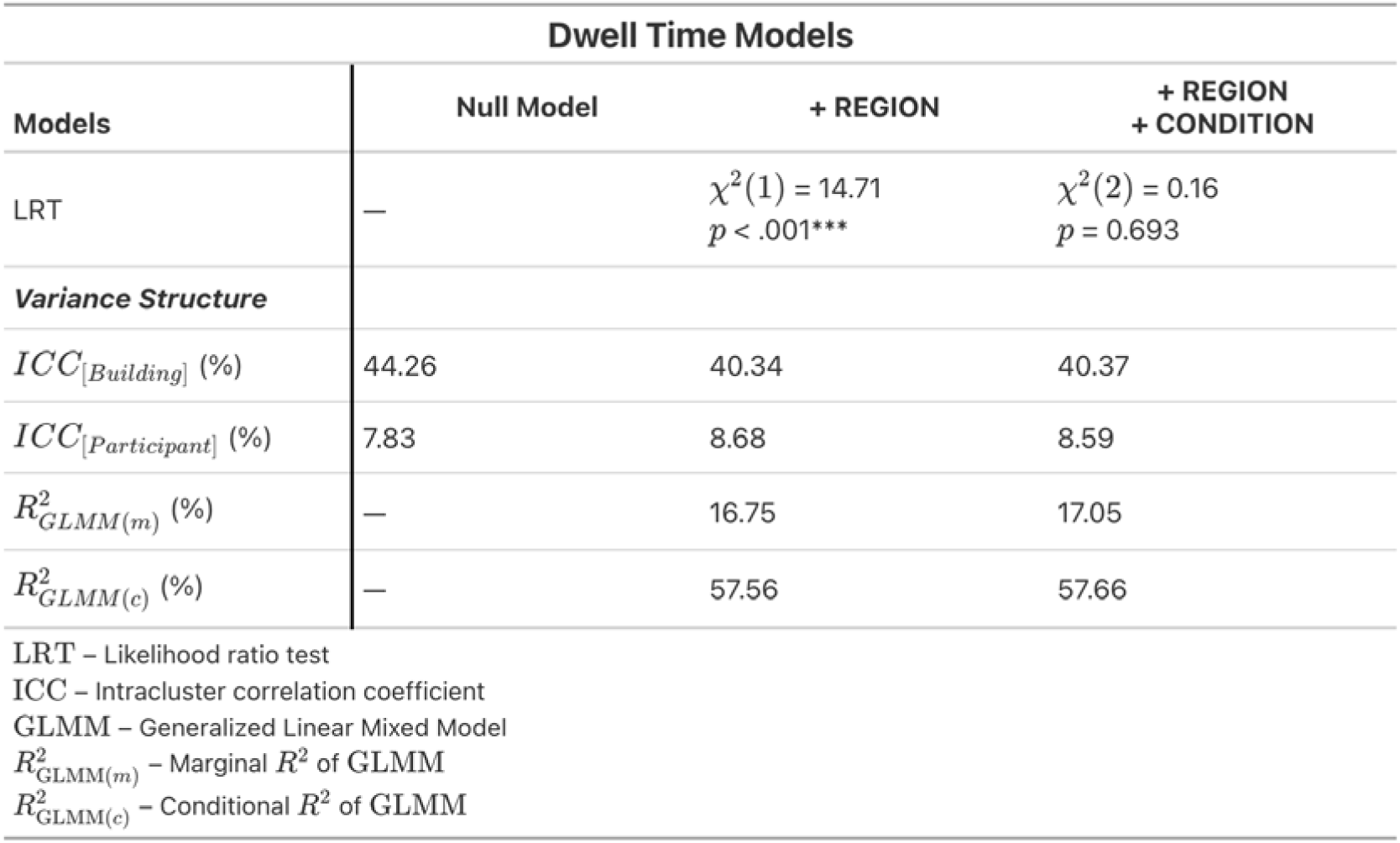
Summary of the generalized linear mixed models for dwell time. Models were built in three steps: a null model with building and participant random effects, followed by the addition of first REGION and then GROUP. The REGION × GROUP interaction was also tested but did not improve fit and is therefore not shown. Each likelihood-ratio test evaluates whether adding a factor improved fit over the preceding model. ICCs indicate the proportions of variance attributable to buildings and participants. Marginal R² represents variance explained by the fixed effects, whereas conditional R² represents variance explained by the complete model, including fixed and random effects.^20^

| **Models** | **Null Model** | **+ REGION** | **+ REGION<br>+ CONDITION** |
|---|---|---|---|
| LRT | — | *χ*<sup>2</sup>(1) = 14.71<br>*p* < .001\*\*\* | *χ*<sup>2</sup>(2) = 0.16<br>*p* = 0.693 |
| ***Variance Structure*** |  |  |  |
| *ICC*<sub>[*Building*]</sub> (%) | 44.26 | 40.34 | 40.37 |
| *ICC*<sub>[*Participant*]</sub> (%) | 7.83 | 8.68 | 8.59 |
| *R*<sup>2</sup><sub>*GLMM*(*m*)</sub> (%) | — | 16.75 | 17.05 |
| *R*<sup>2</sup><sub>*GLMM*(*c*)</sub> (%) | — | 57.56 | 57.66 |

LRT – Likelihood ratio test
ICC – Intracluster correlation coefficient
GLMM – Generalized Linear Mixed Model
*R*<sup>2</sup><sub>GLMM(*m*)</sub> – Marginal *R*<sup>2</sup> of GLMM
*R*<sup>2</sup><sub>GLMM(*c*)</sub> – Conditional *R*<sup>2</sup> of GLMM

### Node Degree Centrality – Global Gaze Pattern

To test whether glaucoma was associated with global gaze behavior, we analyzed NDC as a measure of each building’s connectivity within the gaze graph. NDC, our measure of each building’s connectivity within the gaze graph, was lower in GL than in HC. Adding REGION to the null model with participant and building random intercepts strongly improved model fit (*p* < .001). Unlike dwell time, adding GROUP further improved model fit after REGION had been accounted for (*p* = .010). The REGION × GROUP interaction did not improve fit (*p* = .370). Mean NDC, adjusted for REGION, was lower in GL (3.69, 95% CI [3.14, 4.35]) than in HC (4.83, 95% CI [4.11, 5.68]; Figure 2B). The HC-to-GL rate ratio was 1.31 (95% CI [1.09, 1.58], *p* = .004), indicating that the estimated number of distinct building connections was 31% higher in HC than in GL. Table 2 summarizes the model comparisons; supplementary Table S3 gives the full estimates; supplementary Figure 1 shows the region effects for both outcomes.

**Table 2.** Summary of the generalized linear mixed models for node degree centrality. Models were built in three steps: a null model with building and participant random effects, followed by the addition of first REGION and then GROUP. The REGION × GROUP interaction was also tested but did not improve fit and is therefore not shown. Each likelihood-ratio test evaluates whether adding a factor improved fit over the preceding model. ICCs indicate the proportions of variance attributable to buildings and participants. Marginal R² represents variance explained by the fixed effects, whereas conditional R² represents variance explained by the complete model, including fixed and random effects.^20^

| **NDC Models** |  |  |  |
| **Models** | **Null Model** | **+ REGION** | **+ REGION<br>+ CONDITION** |
|---|---|---|---|
| LRT | — | *χ*<sup>2</sup>(1) = 54.69<br>*p* < .001\*\*\* | *χ*<sup>2</sup>(2) = 6.73<br>*p* < .01\*\* |
| ***Variance Structure*** |  |  |  |
| *ICC*<sub>[*Building*]</sub> (%) | 59.14 | 46.8 | 48.69 |
| *ICC*<sub>[*Participant*]</sub> (%) | 9.18 | 11.91 | 8.3 |
| *R*<sup>2</sup><sub>*GLMM*(*m*)</sub> (%) | — | 25.16 | 27.59 |
| *R*<sup>2</sup><sub>*GLMM*(*c*)</sub> (%) | — | 69.1 | 68.86 |

LRT – Likelihood ratio test
ICC – Intracluster correlation coefficient
GLMM – Generalized Linear Mixed Model
*R*<sup>2</sup><sub>GLMM(*m*)</sub> – Marginal *R*<sup>2</sup> of GLMM
*R*<sup>2</sup><sub>GLMM(*c*)</sub> – Conditional *R*<sup>2</sup> of GLMM

### Association between NDC and visual function

As NDC was reduced in glaucoma but comparable dwell time between two groups, we only examined associations of NDC with glaucoma-associated retinal damage, measured by peripapillary retinal nerve fibre layer (pRNFL) thickness, and visual function including visual acuity (VA) and visual-field mean deviation (MD), using the entire study cohort. We focused on better-eye measures; better-eye MD offers a practical summary of visual-field loss severity for clinical decision-making^21^. As depicted in Figure 3, our exploratory analyses show that NDC increased with better-eye pRNFL thickness (*p* = .04; Figure 3A) and decreased with increasing logMAR VA, indicating poorer acuity (*p* = .001; Figure 3B). There was no significant association with better-eye MD (*p* = .07; Figure 3C). Taken together, retinal structure and visual acuity were associated with NDC.

**Figure 3.**
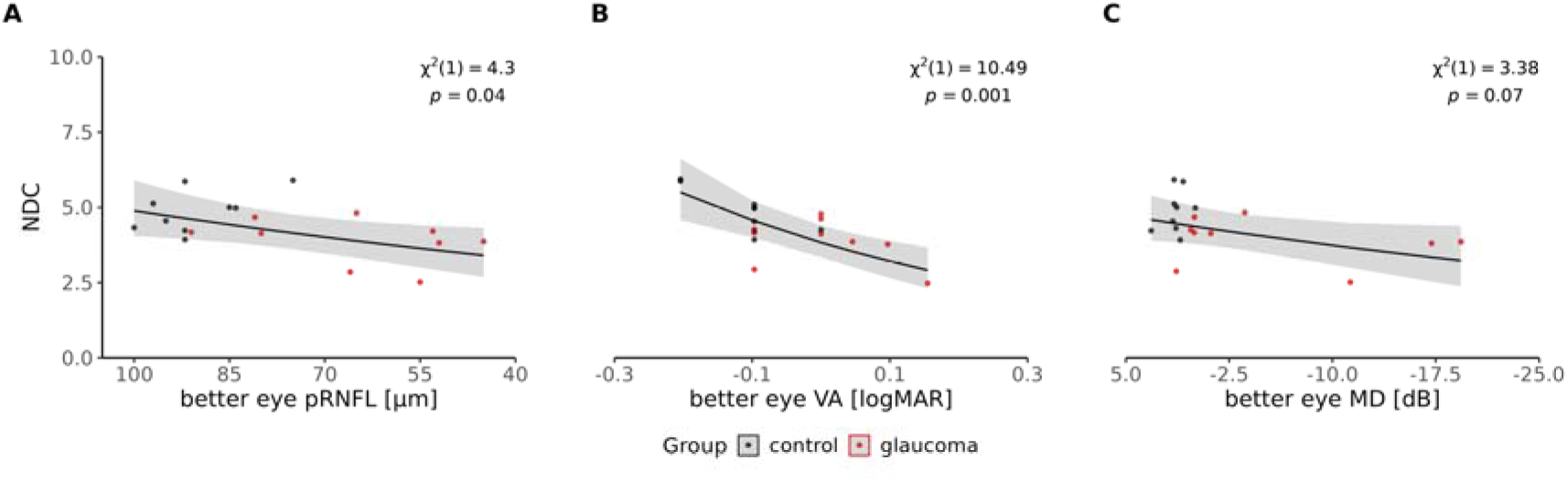
Association between node degree centrality (NDC) and better-eye measures of visual function. Points show individual NDC estimates for HC (black) and GL (red); lines and shaded bands show fitted relationships across both groups and 95% confidence intervals from regression analyses without the group factor. **(A)** NDC increased with peripapillary pRNFL thickness. **(B)** NDC decreased with increasing logMAR visual acuity, corresponding to poorer acuity. **(C)** The association between NDC and visual-field mean deviation (MD) failed to reach significance.

### Pointing task

After exploration, participants performed a pointing task in which they indicated the remembered direction of previously seen target buildings within the inside region of the VR-city. Participants had been told before exploration that a task would follow, to encourage attention during exploration. Performance was measured as the absolute angular error between the target and response directions. Median absolute angular error was 69.6° (IQR [29.7°, 116.6°]) in HC and 67.9° (IQR [20.6°, 127.9°]) in GL.

We expected that 30 min of exploration would be insufficient to learn the city’s layout well enough to perform above chance. The IQRs in both groups included 90°, the mean error under uniformly random pointing. We found no evidence of GROUP effect on pointing error (*p* = .988). Thus, although glaucoma was associated with lower global gaze-graph connectivity, we did not find a difference in pointing performance, which might be associated with the observed floor effect.

## Discussion

In the exploration of a VR-city, we report long-term effects in patients with glaucoma on dwell times to be robust, while NDC is reduced. This contrast suggests disease-induced changes to gaze strategies during exploration, while local gaze attention appeared to be unaffected.

### Global and local gaze patterns in context

Participants with glaucoma showed lower NDC than controls despite similar building dwell times, suggesting a difference in how they linked buildings through gaze during exploration. Walter et al.^12^ identified highly connected buildings as potential landmarks, and another study from them^22^ found that the overall pattern of gaze connections during free exploration was associated with performance on a spatial pointing task. Taken together, these findings suggest that NDC complements dwell time by capturing an aspect of exploration relevant to navigation. It may help us understand how people with glaucoma gather spatial information when finding their way through unfamiliar environments.

Daga et al.^4^ found that participants with glaucoma took longer to complete wayfinding tasks with multiple visual cues, suggesting that successful navigation may require additional time. Considering the exploration phase was limited to 30 min, it is therefore possible that, given longer exploration, patients would develop gaze connectivity more similar to controls. Alternatively, they may prioritize a smaller set of useful environmental features rather than exploring broadly.

Building dwell time did not differ between glaucoma and controls in our setting without an explicit task for the participants. In contrast, in the same setting that we had in our previous VR-city study^15^, we found building dwell times to be affected by peripheral-scotoma simulation. This suggests that glaucoma patients may have developed strategies that allow them to inspect individual buildings for durations similar to controls. This appears to be a long-term effect not be available for during temporary short-term scotoma simulation^15^. An alternative explanation might be related to the stronger visual field loss in the simulated scotoma study, as the majority of the participants in our glaucoma cohort had only moderate visual field defects. However, while glaucoma damage appears sufficient to induce NDC effects discussed above.

Building dwell time can include several fixations, so fewer, longer fixations can yield the same dwell time as more, shorter ones. The groups could therefore differ in individual fixation duration even if they spent similar amounts of time looking at each building. Prior studies that measured fixation duration in glaucoma vary across scene viewing, reading, driving, and visual search^6,7,9,10^. In this respect, dwell time complements fixation duration by capturing how much time a person attends to individual objects while exploring a complex environment. This object-level perspective may help us understand how glaucoma people behave in everyday settings, where they must decide what to inspect and where to look at next.

### Effect of retinal structure change on exploration mechanisms

In the present study, we observed a correlation between NDC reduction and pRNFL thinning across both glaucoma and controls combined, which parallels a similar association of high-level behavioral task and retinal damage we observed in a previous study on glaucoma^11^. In that path-integration study, we found an association of pRNFL thinning with longer travel time and response time; the present finding extends this relationship from navigation speed to a gaze connectivity measure.

NDC lowering was also related to poorer visual acuity whereas we did not find a relation with VF defect on better eye. One possibility is that reduced visual performance encourages inspection of selected buildings and repeated use of fewer viewing sequences, which would reduce distinct connections without necessarily prolonging dwell times. With respect to VF defect, Smith et al.^7^ found that participants with glaucoma looked over a smaller area of natural scenes than controls, but the size of that area was not associated with better-eye VF-defect. Although gaze spread and NDC capture different aspects of exploration, their finding illustrates and our results support that a change in gaze behavior need not follow overall VF loss.

Glaucoma is associated with structural brain changes^1^ and altered visual-cortex responses^23^, both of which have been linked to disease severity. These changes may alter the visual information available to higher-order visuomotor systems that select gaze targets and organize eye movements during navigation^5^. This could lead to a different exploration strategy, in which gaze shifts connect each building to a narrower set of other buildings, contributing to lower NDC.

The NDC changes observed in glaucoma might also be related to adaptive mechanisms to cope with changes to the visual input in the long term, a mechanism that might not be available in the short term^15^. In another pathology inducing peripheral visual field defects similar mechanisms might be in action. Here, Neugebauer et al.^16^ found different gaze behavior in retinitis pigmentosa and simulated tunnel vision despite similar task performance, with several gaze characteristics converging after repeated simulation exposure. Gameiro et al.^24^ likewise reported heterogeneous individual exploration strategies in retinitis pigmentosa. Longitudinal measurements of pRNFL and exploratory gaze in glaucoma might be of assistance to test whether retinal change and adaptation contribute differently to dwell time and connectivity.

### Practical and clinical implications

Activities of daily living, such as shopping and finding one’s way through a neighborhood, require selecting useful visual information as well as seeing it. Associations between visual-field defects and mobility-related quality of life illustrate why conventional clinical measures may not fully capture these difficulties.^25^ Eye movements have been linked to visual-search performance,^26^ and scanning behavior to successful supermarket search.^8^ In this respect, the gaze graph approach we applied might complement perimetry and OCT by describing how patients use remaining vision to connect environmental features for activities of daily living. Moreover, via its potential association with measures of retinal integrity, it might be of value to stage glaucoma, to monitor its progression and to assess therapy success.

### Limitations

Due to the between-group design with nine participants per group, the present study is informative about large effects. Consequently, the observed NDC reduction in glaucoma reflects a robust finding, which suggests potential as a high-level behavioral biomarker in glaucoma diagnostics. In this context, NDC might even reflect progression or therapy effect, as we found it to be directly related to measures of the severity of glaucoma damage. At the same time, future studies with greater sample size that include more advanced glaucoma stages might assist in uncovering effects that could not be documented in the present study, such as dwell time effects and the relation of changes in explorative behavior during navigation to visual field defects in glaucoma.

Investigations in VR-environments have the advantage of control over parameters in settings for complex behavioral testing at a level which is not easily available in real-world settings. They also allow for the exclusion of physical mobility limitations or of safety demands while walking through a real city. However, future studies need to assess the relevance of our finding of altered explorative behavior during navigation in a VR environment for ADL in the real world. Such an approach would also be of benefit in future applications, as some participants, e.g. sensitive to cyber/motion-sickness, cannot easily undergo VR testing.

## Conclusion

State-of-the-art glaucoma management is centered on ocular assessments and therapy, neglecting consequences on high-level skills essential to cope with activities of daily life. Here we took a step toward addressing this gap by relating retinal damage to changes in gaze strategies during visual exploration, laying the groundwork for studies with larger cohorts.

## Acknowledgements

We appreciate the help of technicians and orthoptists from the Eye Clinic at OVGU for the recruitment and eye examinations.

## Data Availability

The data are available upon request from the corresponding author. Analysis code is available at https://github.com/SanD94/gaze-graphs-in-spatial-navigation.

## Author Contributions

Conceptualization: SA, JLW, PK, MBH.

Methodology: SA, JLW, PK, MBH.

Investigation: SA, PK, MBH.

Data curation: SA.

Formal analysis: SA, KOA, PK, MBH.

Writing – original draft: SA, MBH.

Writing – review & editing: SA, JLW, KOA, PK, MBH.

All authors read and approved the final manuscript.

## Additional Information

The authors declare no competing interests.

