## Supplementary material for "Effects of Glaucoma on Gaze Behavior during the Exploration of a Virtual City — a pilot study"

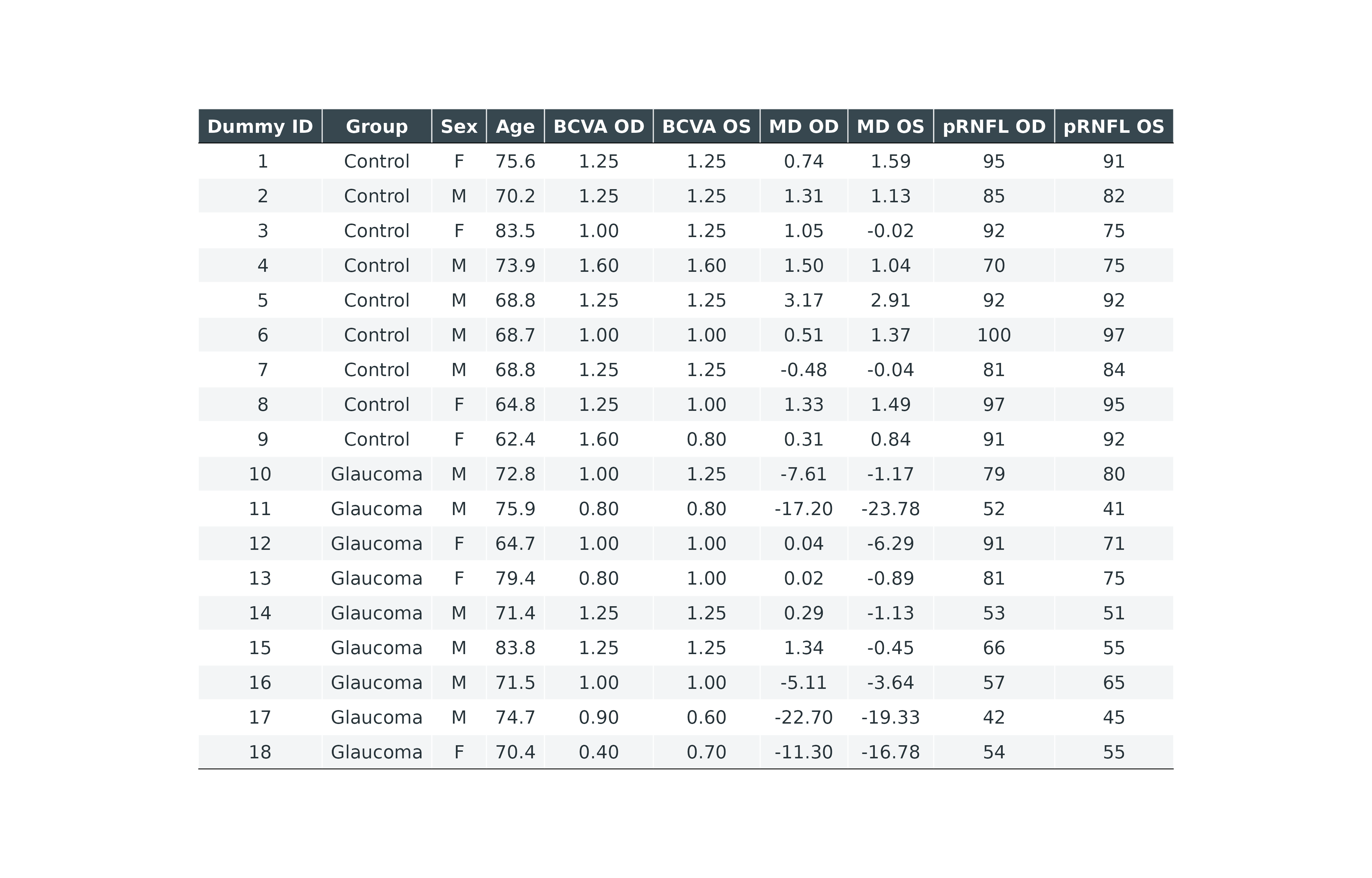

**Supplementary Table S1. Clinical participant characteristics.** Individual demographic and ophthalmological measurements are shown for the control and glaucoma groups. Dummy ID denotes the anonymized participant identifier. Age is expressed in years; F, female; M, male. Best-corrected visual acuity (BCVA) is expressed in decimal units; visual-field mean deviation (MD) in decibels (dB); and peripapillary retinal nerve fibre layer (pRNFL) thickness. OD and OS denote the right and left eyes, respectively.

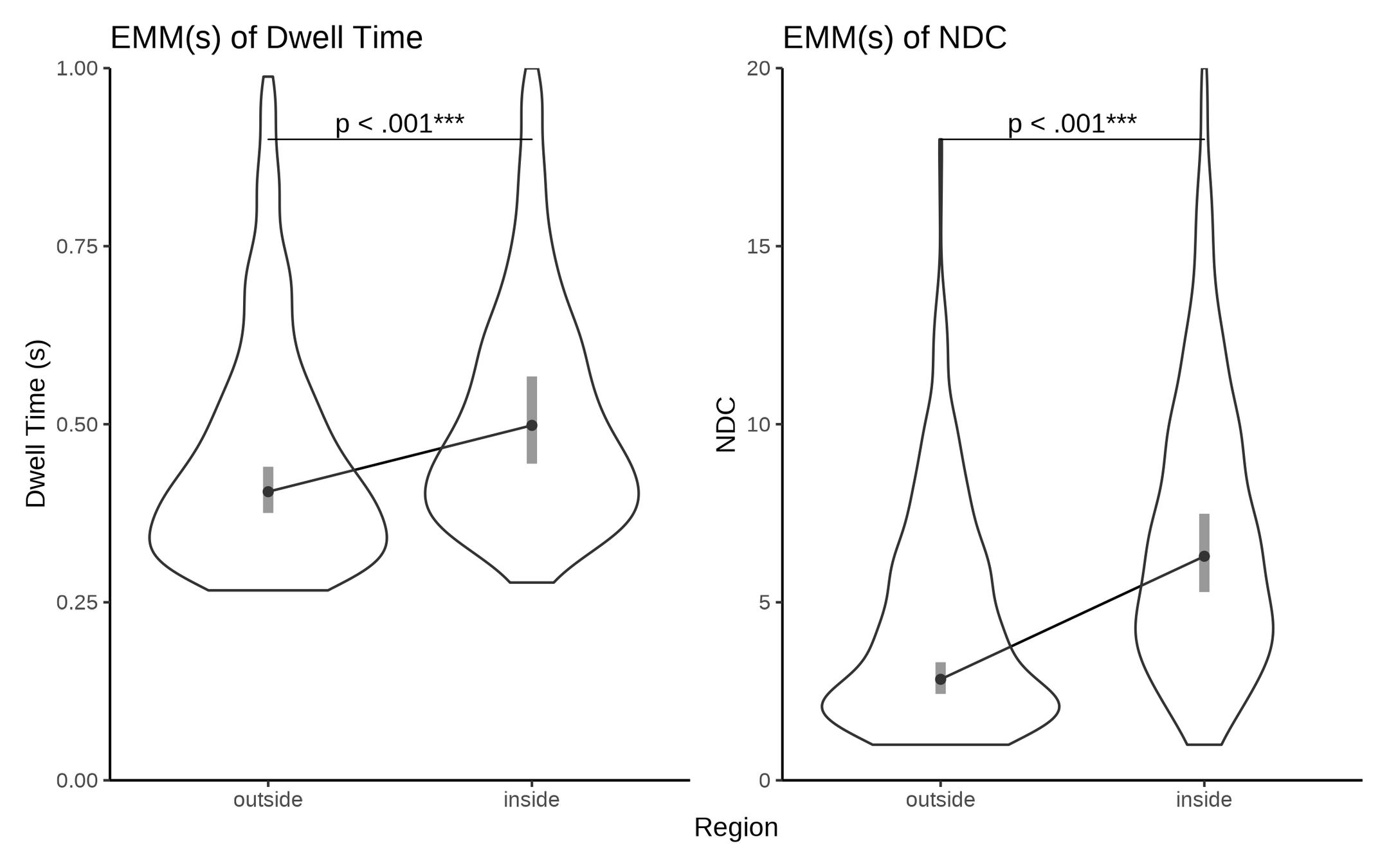

**Supplementary Figure 1. Effect of region on dwell time and node degree centrality (NDC).** Buildings inside the region accessible to participants could be approached during exploration, whereas outside buildings remained visible and could be viewed but could not be approached. Violin plots show the raw distributions; black points and grey vertical bars show estimated marginal means and 95% confidence intervals from the additive generalized linear mixed models, adjusted for group and including participant and building random intercepts. Left: dwell time in seconds. Right: NDC, the number of distinct buildings connected to a given building by gaze transitions. Estimates are shown on the response scale; annotations report the region comparisons.

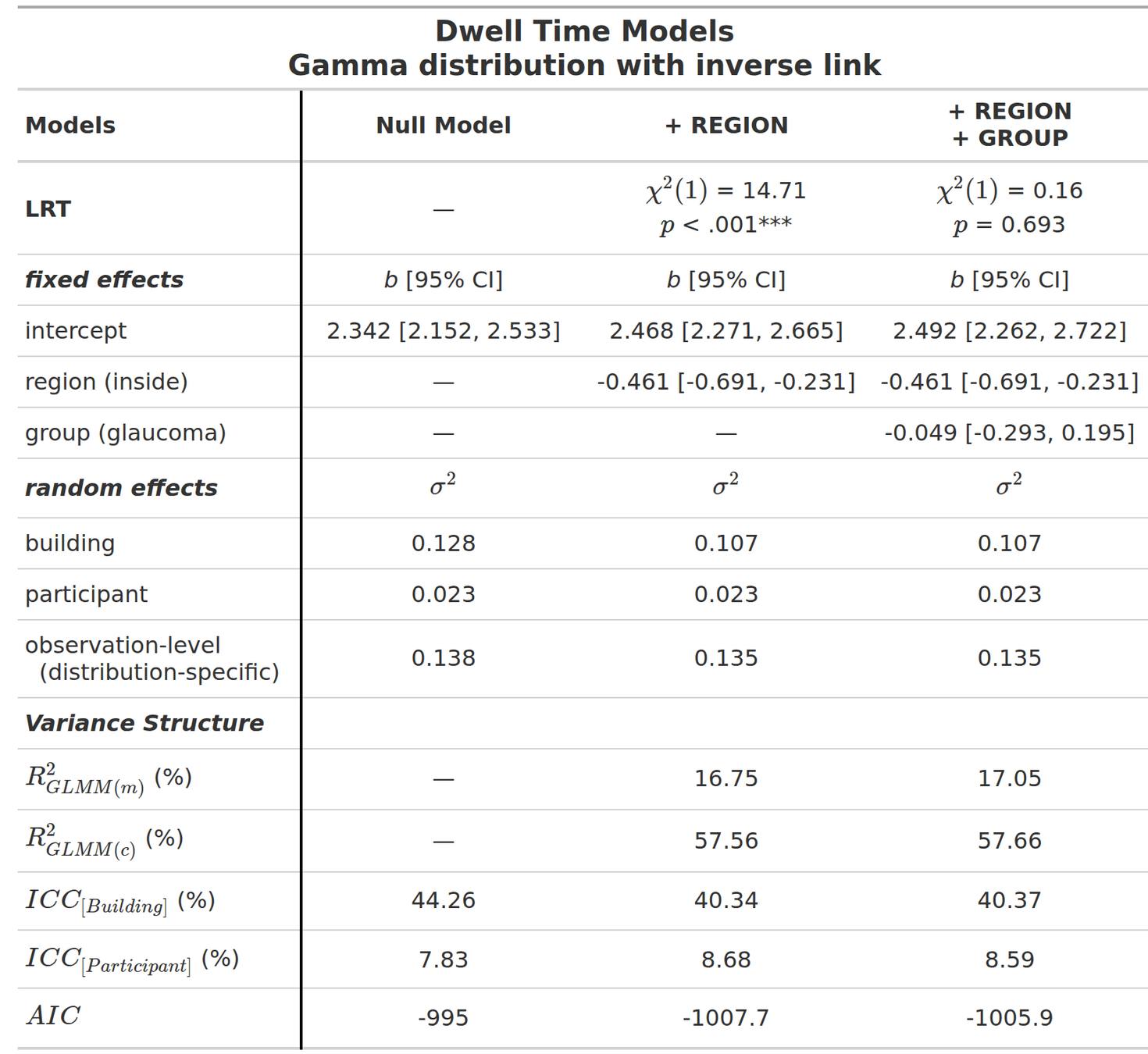

**Supplementary Table S2. Detailed report on the** **generalized linear mixed models for dwell time.** Gamma models with an inverse link were built by adding REGION and then GROUP to a null model with participant and building random intercepts. Each likelihood-ratio test (LRT) compares a model with the preceding model. Fixed-effect coefficients (*b*) and 95% confidence intervals (CIs) are on the inverse-link scale, with outside buildings and controls as reference categories; negative coefficients indicate longer dwell times on the response scale. σ² denotes variance components. Marginal R² describes variance explained by fixed effects; conditional R² includes fixed and random effects. ICC denotes the intraclass correlation coefficient; AIC, the Akaike information criterion. R² and ICC are expressed as percentages. Dashes indicate entries not applicable or not reported. The REGION × GROUP interaction is not shown.

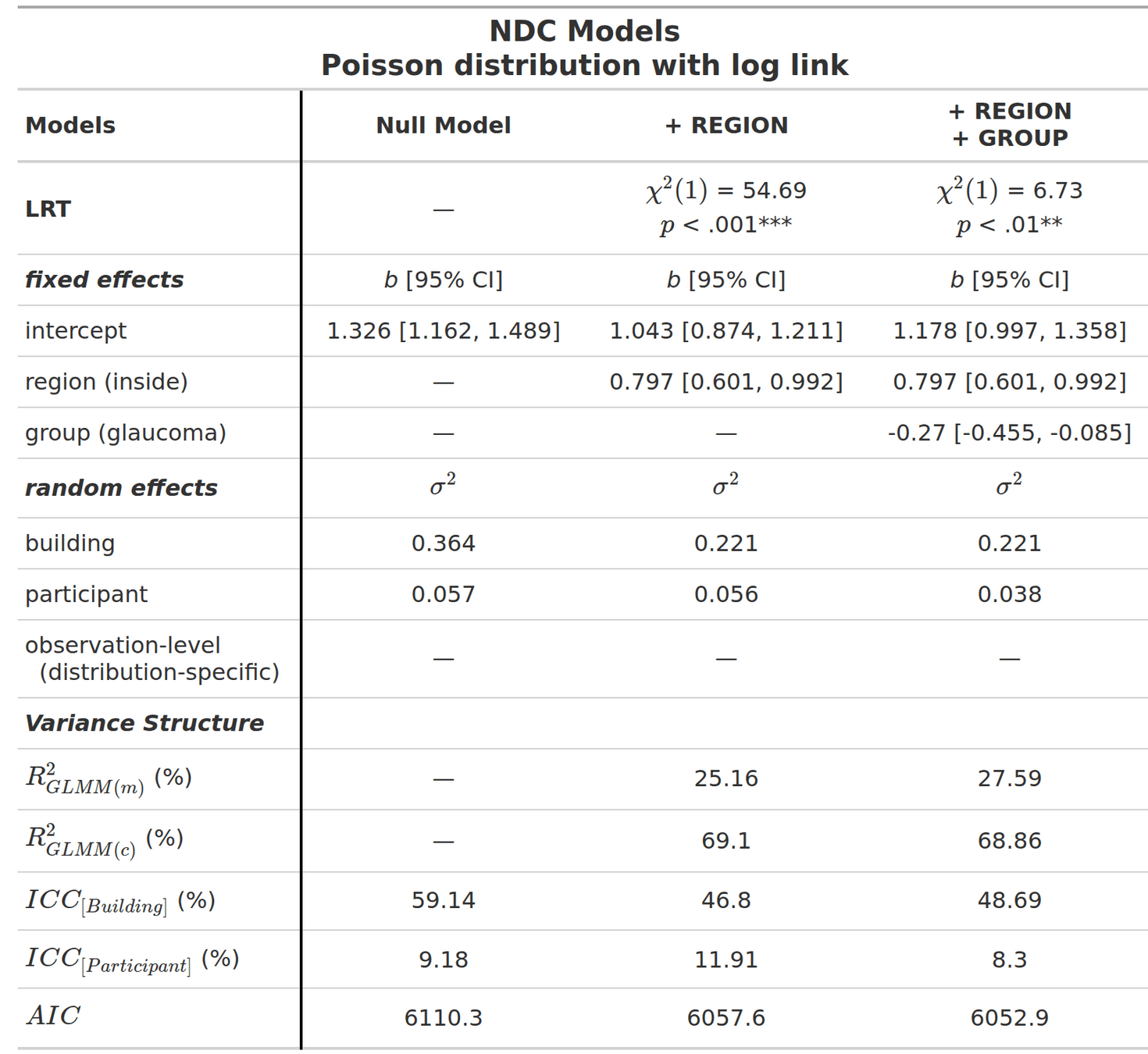

**Supplementary Table S3. Detailed** **report on the generalized linear mixed models for node degree centrality (NDC).** Poisson models with a log link were built by adding REGION and then GROUP to a null model with participant and building random intercepts. Each likelihood-ratio test (LRT) compares a model with the preceding model. Fixed-effect coefficients (*b*) and 95% confidence intervals (CIs) are on the log scale, with outside buildings and controls as reference categories; exponentiating a coefficient gives the corresponding rate ratio. σ² denotes variance components. Marginal R² describes variance explained by fixed effects; conditional R² includes fixed and random effects. ICC denotes the intraclass correlation coefficient; AIC, the Akaike information criterion. R² and ICC are expressed as percentages. Dashes indicate entries not applicable or not reported. The REGION × GROUP interaction is not reported as it’s not significant.

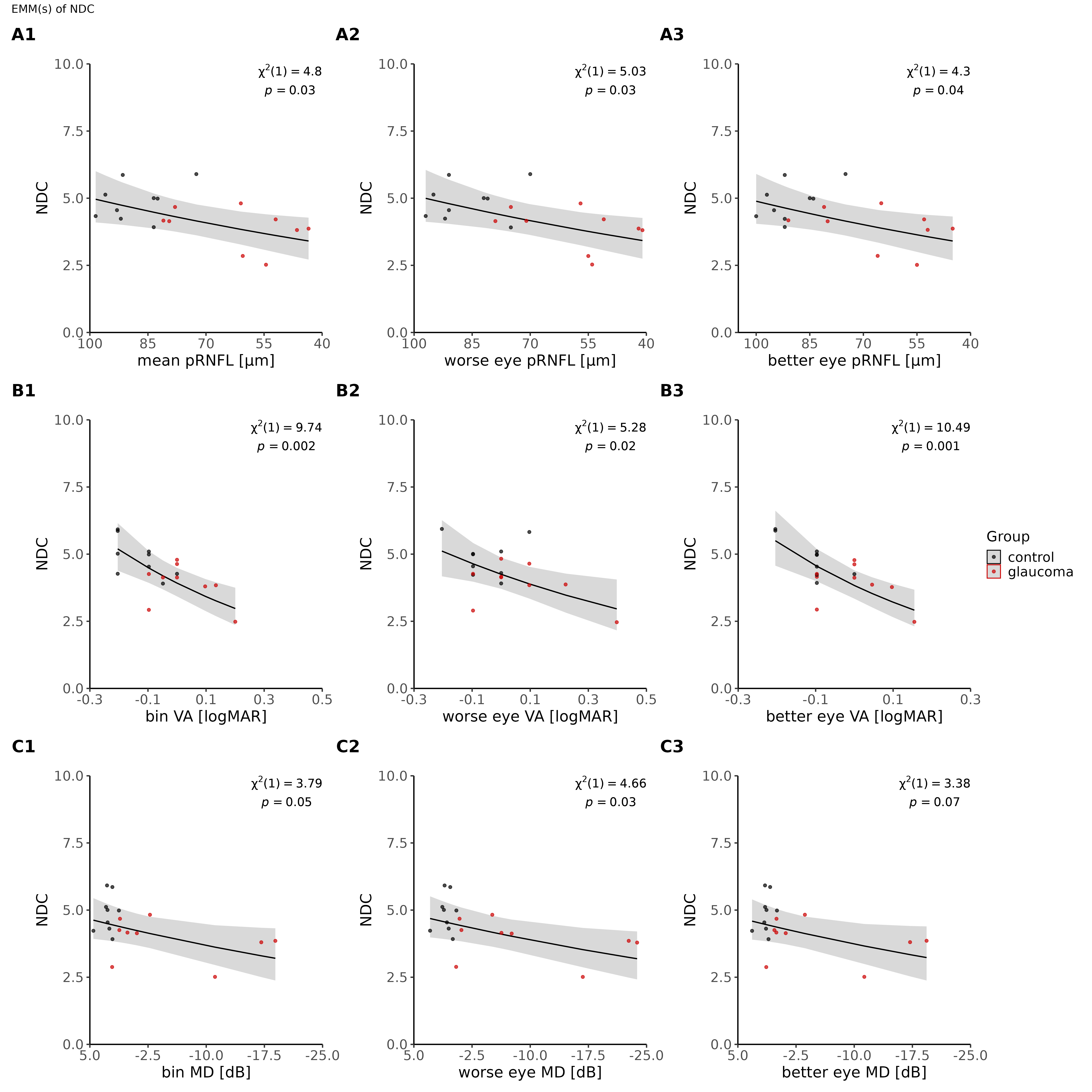

**Supplementary Figure 2. Associations between node degree centrality (NDC), retinal structure, and visual function.** Points show controls (black) and glaucoma (red); lines and bands show fitted relationships and 95% CIs. Better/worse values were selected separately: higher/lower MD and pRNFL thickness, and lower/higher logMAR VA. “Bin” MD was estimated by quadratic summation of monocular MD in linear units and reconversion to dB. “Bin” VA used recorded binocular logMAR VA, or mean monocular logMAR VA when unavailable. **(A1–A3)** Mean pRNFL thickness and the eye-specific measures. **(B1–B3)** Binocular, worse-eye, and better-eye VA. **(C1–C3)** Corresponding MD measures. The pRNFL and MD axes decrease from left to right; annotations show χ²(1) and *p* values. The significant worse-eye MD association was sensitive to extreme observations and should be interpreted cautiously.
